# Post-transcriptional buffering in human skeletal muscle

**DOI:** 10.64898/2026.12.03.771027

**Authors:** Daniil V. Popov, Ivan V. Kulakovskiy, Mira A. Orlova, Andrey I. Buyan

**Author notes:** Corresponding authors: Daniil V. Popov Andrey I. Buyan.

## Abstract

Post-transcriptional protein buffering is a process that compensates for changes in gene and/or mRNA copy number to prevent proportional changes in specific proteins. We examined the influence of post-transcriptional protein buffering on changes in the human skeletal muscle proteomic profile (∼1,800 proteins and corresponding mRNAs) after short-term and chronic reductions in physical activity and aging, as well as in comparisons of skeletal muscles with differing functional capabilities – *m. vastus lateralis* and *m. soleus*. Surprisingly, most mRNA changes (∼82% of differentially expressed mRNAs included in the analysis) induced by 3-wk bed rest and chronic inactivity were not accompanied by detectable changes in protein abundance, consistent with post-transcriptional buffering. However, complex chronic influences (combined impact of aging, chronic inactivity and inflammation) reduced this proportion to 60%, and it was only 22% for the difference between the two muscles. The activation of this mechanism is apparently limited to genes with particular functions, yet it is strongly modulated by the physiological context (e.g., kind of cell stress). Finally, we examined the contribution of protein abundance regulation at the mRNA level to changes in the proteomic profile. Among the proteins with altered abundance, the proportion of proteins regulated at the mRNA level was only ∼30% (range 4% to 57%), indicating a strong contribution of post-transcriptional regulation via protein degradation and/or synthesis. In conclusion, our study revealed, for the first time, the role of post-transcriptional buffering in gene expression regulation in human skeletal muscle under physiological perturbations.

## Introduction

Under normal conditions, skeletal muscle accounts for more than one-third of body mass and plays a key role in regulating carbohydrate and lipid metabolism, as well as insulin sensitivity in the human organism. A decline in skeletal muscle mass and function – resulting from chronic physical inactivity or short-term and, especially, prolonged disuse – is an important factor in the development of various pathologies, including metabolic disorders, obesity, type 2 diabetes, sarcopenia, cardiovascular disease, depression, and chronic fatigue syndrome, as well as a reduction in quality of life [1–3]. The functional capabilities of skeletal muscle (maximal strength, aerobic performance or endurance, the ability to oxidize fats and carbohydrates, and insulin sensitivity) depend on muscle size/mass and the concentration of various muscle proteins.

In turn, these parameters are regulated by changes in the rates of protein synthesis and degradation and in gene expression (mRNA levels). Therefore, investigating the mechanisms regulating the abundance of various proteins in skeletal muscle is both a fundamental and an important applied task.

The mechanism regulating protein abundance at the level of mRNA expression has long been a subject of discussion in the literature. Studies on various cell types and tissues [4, 5], including human skeletal muscle [6], have demonstrated a weak correlation between changes in mRNA levels and the levels of the corresponding proteins. One of the explanations for this discrepancy is dosage compensation or post-transcriptional protein buffering – a process that compensates for changes in gene and/or mRNA copy number to prevent proportional changes in specific proteins. Key mechanisms of post-transcriptional protein buffering include: *i*) translational buffering, when changes in mRNA copy number are compensated at the level of ribosome occupancy [7]; *ii*) post-translational buffering, when changes in mRNA copy number are compensated at the protein level through post-translational modifications leading to protein degradation [8]. Examples of protein buffering include maintaining the stoichiometry of protein complexes during increased expression of the gene encoding one of the proteins of that complex [8, 9]. Another example is maintaining stable levels of key cellular proteins during abrupt changes in gene dosage caused by aneuploidy in cancer cells [7, 9]. The effects of acute and chronic stress on protein buffering have been studied predominantly in model systems (cultured cells, yeast). In human skeletal muscles, various long-term endurance and resistance trainings were shown to affect proteins independently of the transcriptome changes, suggesting regulation at the translational or post-translational level [6, 10].

We aimed to determine the influence of post-transcriptional protein buffering on changes in the human skeletal muscle proteomic profile under physiological perturbations: after short-term and chronic reductions in physical activity, during aging, as well as in comparisons of skeletal muscles with differing functional capabilities. For this, we processed – using a unified algorithm – sets of raw proteomic (quantitative mass spectrometry-based proteomics) and transcriptomic (RNA-sequencing) data that we had previously obtained using identical sample preparation and analysis protocols [11, 12]. This approach made it possible to assess the proportion of differentially expressed genes showing post-transcriptional protein buffering under various experimental conditions, and to determine how this depends on the duration and magnitude of the experimental impact, as well as on gene functions.

## Materials and Methods

All studies were approved by the Biomedical Ethics Committee of the Institute of Biomedical Problems of the RAS (Protocols No. 599, 6 October 2021 and No. 621, 8 August 2022 – studies with healthy individuals) or by the Ethics Committee of the Medical Research and Educational Center of Lomonosov Moscow State University (Protocol No. 2/20, 16 March 2020 – studies with patients) in compliance with the Declaration of Helsinki. All volunteers provided written informed consent for participation and skeletal muscle biopsy.

### Organization of experiments

#### Effect of short-term disuse (3-wk bed rest)

The study design was described previously [12]. Briefly, biopsies from the middle part of *m. soleus* of 10 healthy males (median age 28 and interquartile range [27–33] years; BMI: 23.4 kg/m² [22.3–26.9 kg/m²]) were obtained using a Bergström needle with aspiration under local anesthesia (2 ml of 2% lidocaine) 14 days prior to and 20 days following the start of head-down (−6°) bed rest.

#### Effect of chronic inactivity and inflammation (YP vs. YH)

The advanced stage of symptomatic osteoarthritis in the knee or hip has been employed as a model for investigating the impact of chronic inactivity and inflammation on human skeletal muscle [13–16]. Design of the study was described previously [11]. Briefly, samples from *m. vastus lateralis* of 15 young healthy volunteers (YH; 35 [28–38] years, M:F = 13:2, BMI 23.4 kg/m² [21.8–24.3 kg/m²]) were taken as described above. Samples from *m. vastus lateralis* of 8 young patients with advanced-stage, primary symptomatic knee/hip osteoarthritis (YP; 39 [37–42] years, M:F = 7:1, BMI 25.8 kg/m² [25.7–29.8 kg/m²]) were taken immediately before knee/hip replacement surgery.

#### Effect of aging in patients with osteoarthritis (OP vs. YP)

Design of the study was described elsewhere [11]. Briefly, samples from *m. vastus lateralis* of 37 older patients with advanced-stage, primary symptomatic knee/hip osteoarthritis (OP; 72 [69–77] years, M:F = 5:32, BMI 30.0 kg/m² [27.0–33.6 kg/m²]) were taken immediately before knee/hip replacement surgery. A comparison of OP and YP made it possible to evaluate age-related changes in patients occurring against the background of a comparable level of chronic physical inactivity and inflammation [11], i.e., related mainly to primary aging – an innate maturational process.

#### Combined effect of aging, chronic inactivity and inflammation (OP vs. YH)

Samples from *m. vastus lateralis* of 15 young healthy volunteers (YH) were taken using a Bergström needle as described in section *Effect of chronic inactivity and inflammation*. A comparison of OP *vs.* YH (age-related changes in older patients relative to young healthy people) made it possible to evaluate the overall effect of primary aging and secondary aging (the effects of the environment and/or pathological processes – chronic inactivity and inflammation) on gene expression in skeletal muscle.

#### Comparison of muscles with differing functional capabilities

As described elsewhere [12], biopsies from the middle part of *m. vastus lateralis* and *m. soleus* of 12 healthy males (aged 28 [27–33] years; BMI: 23.4 kg/m² [22.3–26.9 kg/m²]) were obtained using a Bergström needle.

### RNA sequencing and data processing

As described previously [11, 12], a frozen tissue sample (∼15 mg) was homogenized at 4°C in 500 μl of a lysis buffer (LRU-100-50, Biolabmix, Russia) using a plastic pestle and a drill (200 rpm, ∼ 30 s). Total RNA was extracted by the phenol–chloroform method followed by selective binding to a silica membrane. For each sample RIN was >7. Strand-specific RNA libraries were prepared from 500 ng of total RNA using the NEBNext Ultra II Directional RNA Library Prep Kit by poly(A)-selection (New England Biolabs, USA). Single-end sequencing was performed on a NextSeq 550 analyzer (Illumina, USA) with a read length of 75 bp and an average of ∼60 million reads per sample.

Sequencing quality was assessed using the *FastQC* tool (v0.11.5, RRID:SCR_014583), and low-quality reads were removed using *Trimmomatic* (v0.36, RRID:SCR_011848). High-quality reads were mapped to the human reference genome GRCh38.p13 primary assembly using HISAT2 v2.2.1 (RRID:SCR_015530). The number of uniquely mapped reads overlapping exons of each gene was determined using the featureCounts function of the *Rsubread* package (SCR_016945) in R and Ensembl annotation GRCh38.101. Transcript abundance used for expression-based filtering was estimated as TPM (Transcripts Per Million) using *kallisto* v0.46.2 (SCR_015687). Protein-coding genes, including polymorphic and translated pseudogenes, with maximum TPM > 1 for each comparison were retained for differential expression analysis using DESeq2 v1.42. For comparisons between muscles and for examining the effects of 3-wk bed rest, a Wald test with subject included in the design formula (paired design), followed by Benjamini–Hochberg correction, was used. For comparisons among the YH, YP, and OP groups, an unpaired Wald test with Benjamini–Hochberg correction was applied. Differentially expressed genes (DEGs) were defined as protein-coding genes with *p_adj_* < 0.01 and |log_2_ FC| ≥ 0.32, i.e., a ≥ 1.25-fold change in either direction (see section *DEG and DEP magnitude threshold and buffering ratio*).

### Quantitative mass spectrometry-based proteomics and data processing

As described previously [11, 12], a piece of frozen tissue (∼10 mg) was homogenized in 140 μl of lysis buffer (4% sodium dodecyl sulfate, 0.1 M Tris and 0.1 M dithiothreitol, *pH* 7.6). The lysate was heated (95°C, 5 min), transferred to an AFA microtube, sonicated (average power 20 W, 30 s × 4) using an ME220 sonicator (Covaris, USA), and centrifuged (5 min, 30,000 × g). The proteins (85 μg) were transferred to an S-Trap column (ProtiFi, USA) for proteolytic digestion (2 h at 47°C) and labeled with isobaric tags (TMT 10-plex or 16-plex kit, Thermo Scientific, USA). The mixture of labeled peptides was separated using high *pH* reversed-phase LC fractionation (HPLC 1200, Agilent, USA) to obtain 12 fractions. Each fraction was analyzed twice using an HPLC Ultimate 3000 RSLC nanosystem (Thermo Scientific, USA) and a Q Exactive HF-X Hybrid Quadrupole-Orbitrap mass spectrometer (Thermo Scientific, USA) equipped with a nanoelectrospray ion source operated in positive ionization mode.

Peptide and protein identification and search were conducted using the MaxQuant platform (version 2.1.4.0; Max Planck Institute for Biochemistry, SCR_014485) using default settings (FDR for peptides 1%, N-terminal acetylation and oxidation of methionine as variable modifications, and carbamidomethylation of cysteine as a fixed modification) and the *Isobaric match between runs* and *PSM-level weighted ratio normalization* functions [17]. After filtration (potential contaminants and blood-related proteins, reverse peptides, peptides identified only by site), proteins identified by more than one peptide (unique+razor) were selected using the Perseus platform (1.6.5; Max Planck Institute for Biochemistry, SCR_015753). Reporter ion intensities were log-transformed and normalized to the median. For comparing different muscles and examining the effects of 3-wk bed rest, the paired Welch t-test with permutation-based FDR (*q* < 0.05) was used to define differentially expressed proteins. For comparisons among the YH, YP, and OP groups, the one-way analysis of variance with Benjamini-Hochberg corrected *q*-value < 0.05 was applied. Differentially expressed proteins (DEPs) were defined using *post-hoc* analysis (Tukey’s test; *p_adj_* < 0.05). To compare protein groups with mRNA, the mRNA encoding proteins in that group with the highest expression was selected.

### DEG and DEP magnitude threshold and buffering ratio

A magnitude threshold for DEPs was not used in this study because: *i*) even minor differences in the levels of some proteins may affect the cell; and *ii*) the TMT tags used can exhibit ratio compression during MS2, which may underestimate the magnitude of changes in the levels of certain proteins [18].

On the other hand, we used a magnitude threshold for DEGs to account for the transcriptional noise and leave only biologically relevant expression differences. To choose the threshold for RNA, the fraction of DEPs and DEGs changing in the same direction was compared (same sign of log_2_ (Fold Change [FC]), concordant cases). This analysis was performed for: (1) mRNAs with |log_2_ FC| greater than the variable threshold (Fig. 1, left), (2) lower than the threshold (Fig. 1, middle), and (3) mRNAs and proteins which show no significant changes (*p_adj_* ≥ 0.01 and 0.05, respectively), to check if their concordance deviates from random (Fig. 1, right). Eventually, we decided to use the fold change threshold of 25% (|log_2_ FC| ≥ 0.32) since a lower threshold resulted in a sharp decrease in concordance between DEGs and DEPs (Fig. 1, middle, first 4 dots corresponding to 6, 45, 111 and 185 significant mRNA-protein pairs with |log_2_ FC| ≤ 0.15, 0.2, 0.25, and 0.3, respectively). Contrary, a higher threshold resulted in fewer findings (Fig. 1, left, 791 and 712 significant pairs with |log_2_ FC| > 0.3 and 0.35, respectively). Moreover, the concordance of non-significant pairs turned out to be only slightly higher than chance: 0,50–0,57 (Fig. 1, right), indicating transcriptional noise.

**Figure 1.**
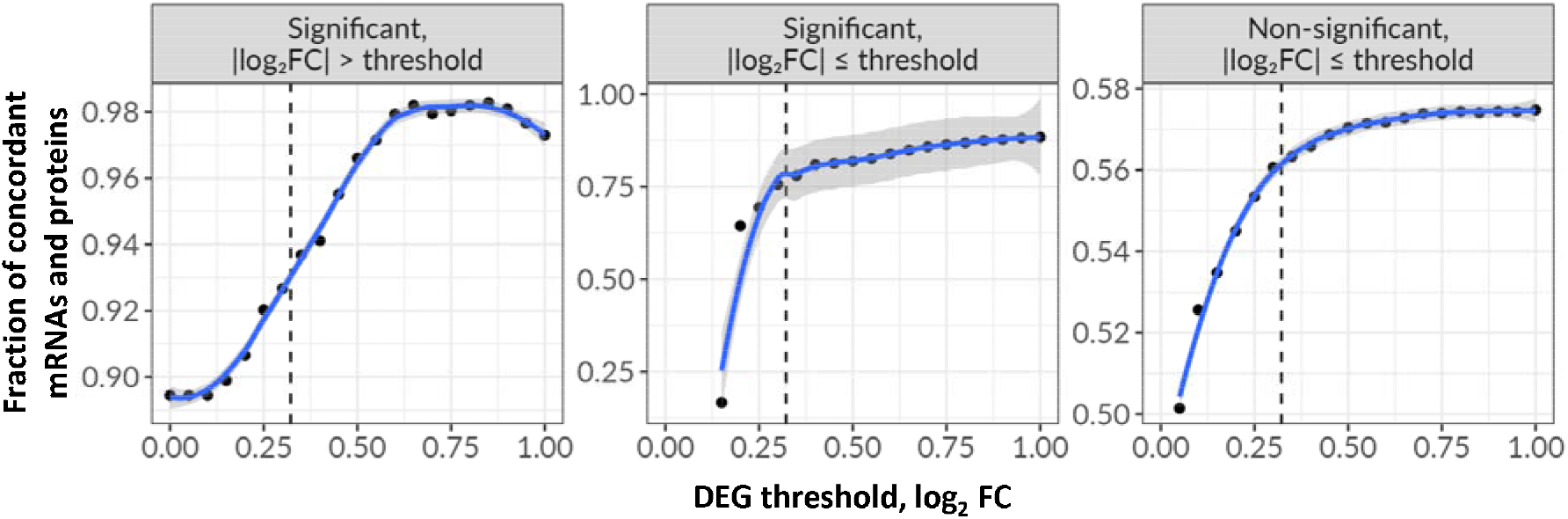
Choosing the magnitude threshold for differentially expressed genes. The figures show the dependence of the fraction of concordant significant (left, middle) or non-significant (right) DEGs and DEPs on the magnitude threshold for differentially expressed genes (DEGs). For each threshold, fraction of concordant gene-protein pairs was calculated either for DEGs and DEPs demonstrating |log_2_ FC| > threshold (left) or ≤ threshold (middle, right). The results of all 5 comparisons (3-wk bed rest, YP *vs.* YH, OP *vs.* YP, OP *vs.* YH, and VL *vs.* S) were concatenated. Grey area shows the 95% confidence interval of the smoothed fit. Dashed line corresponds to |log_2_ FC| = 0.32.

To quantitatively characterize post-transcriptional buffering, a buffering ratio (*BR*) was calculated by analogy with the approach proposed by [9] using FC threshold for DEGs to exclude insufficient changes in the mRNA copy number:

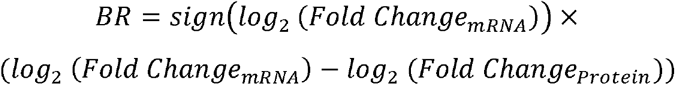

### Protein half-life

Data on the stability of human orthologs proteins were obtained from a mass spectrometry study that examined the half-live of isotopically labeled proteins in mouse skeletal muscle [19].

### Functional enrichment analysis

A functional enrichment analysis for biological processes and cellular components (UniProt Keywords BP/CC) was performed against genes encoding detected proteins (∼1,800 genes) using the DAVID tool v2023q4 (RRID:SCR_001881) (modified Fisher’s exact test with Benjamini correction, *p_adj_*<0.05).

## Results and Discussion

In each experiment, ∼1,800 proteins were detected, mainly highly abundant sarcomeric/contractile and mitochondrial proteins, translation regulators, chaperones, etc. (Supporting Information Table S1). Analysis of the corresponding mRNAs showed that, in 3 out of 5 experiments, the number of differentially expressed genes was greater than the number of proteins with altered abundance (Fig. 2A). The relationship between protein levels and the levels of corresponding mRNAs, as well as differentially expressed genes with compensated changes in mRNA expression are shown in Figure 2B.

**Figure 2.**
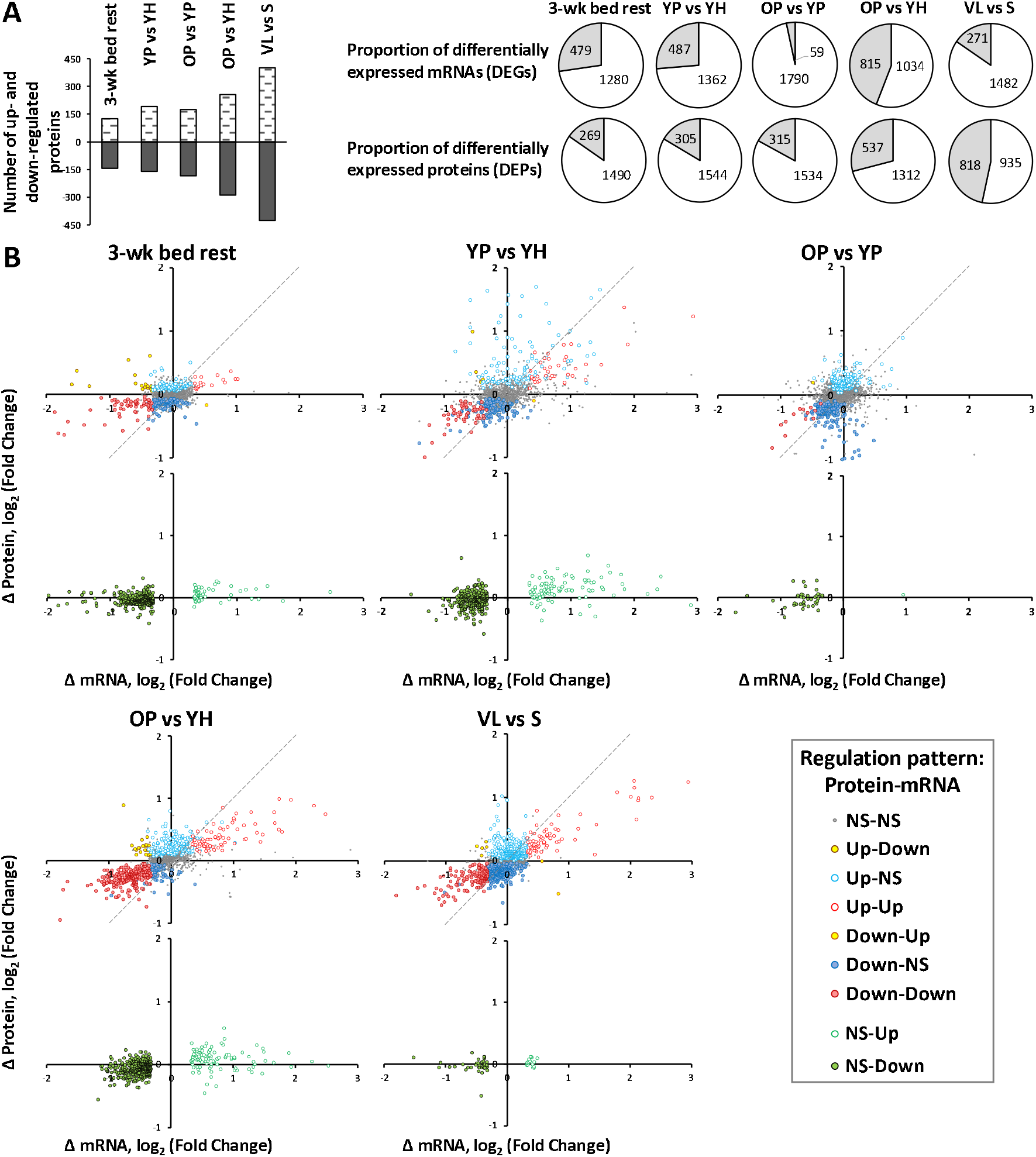
Effect of various experimental conditions on changes in mRNA expression and protein abundance. A – The number of up- and down-regulated proteins in all experiments. The proportion of differentially expressed proteins and mRNAs (grey sectors) depends on the experimental conditions. Only detected proteins (∼1,800) and corresponding mRNAs were included in the analysis. B – The relationship between changes in mRNAs and proteins in different experiments. Green points indicate genes showing post-transcriptional buffering: no change (NS) in protein along with a change (Up or Down) in mRNA expression. Other colors show different patterns of protein regulation (with or without change in mRNA expression). Dashed line is *y = x*.

We identified proteins regulated by the mRNA level and exhibiting post-transcriptional buffering by determining differentially expressed mRNAs and proteins (see Methods). For genes showing changes in both protein and mRNA level, the median of the buffering ratio was 0.26– 0.48 across experiments; that is, changes in mRNA expression were 1.2–1.4 times more pronounced than changes in the abundance of their proteins. For genes exhibiting post-transcriptional buffering, this ratio was 0.33–0.91 (Supporting Information Table S1).

Theoretically, post-transcriptional buffering may be observed to varying degrees for all differentially expressed genes. Therefore, to avoid bias of applying strict gene buffering criteria, we started by comparing the distribution of the buffering ratio and the correlation between DEGs and DEPs log_2_ Fold Changes for all DEGs across experiments (Fig. 3A). Interestingly, these parameters varied significantly across datasets (Fig. 3A and B), indicating the specific nature of the effects of different experimental conditions on post-transcriptional buffering. To define this nature, we ranked the experiments according to their duration and complexity: 3-wk disuse (bed rest), chronic physical inactivity in young adults (YP *vs.* YH), aging at a comparable level of physical inactivity and inflammation (OP *vs.* YP), and more complex experimental conditions: aging with markedly decreased physical activity and increased inflammation (OP *vs.* YH), as well as chronic difference in skeletal muscle innervation and motor activity (VL *vs.* S) (Fig. 3C).

**Figure 3.**
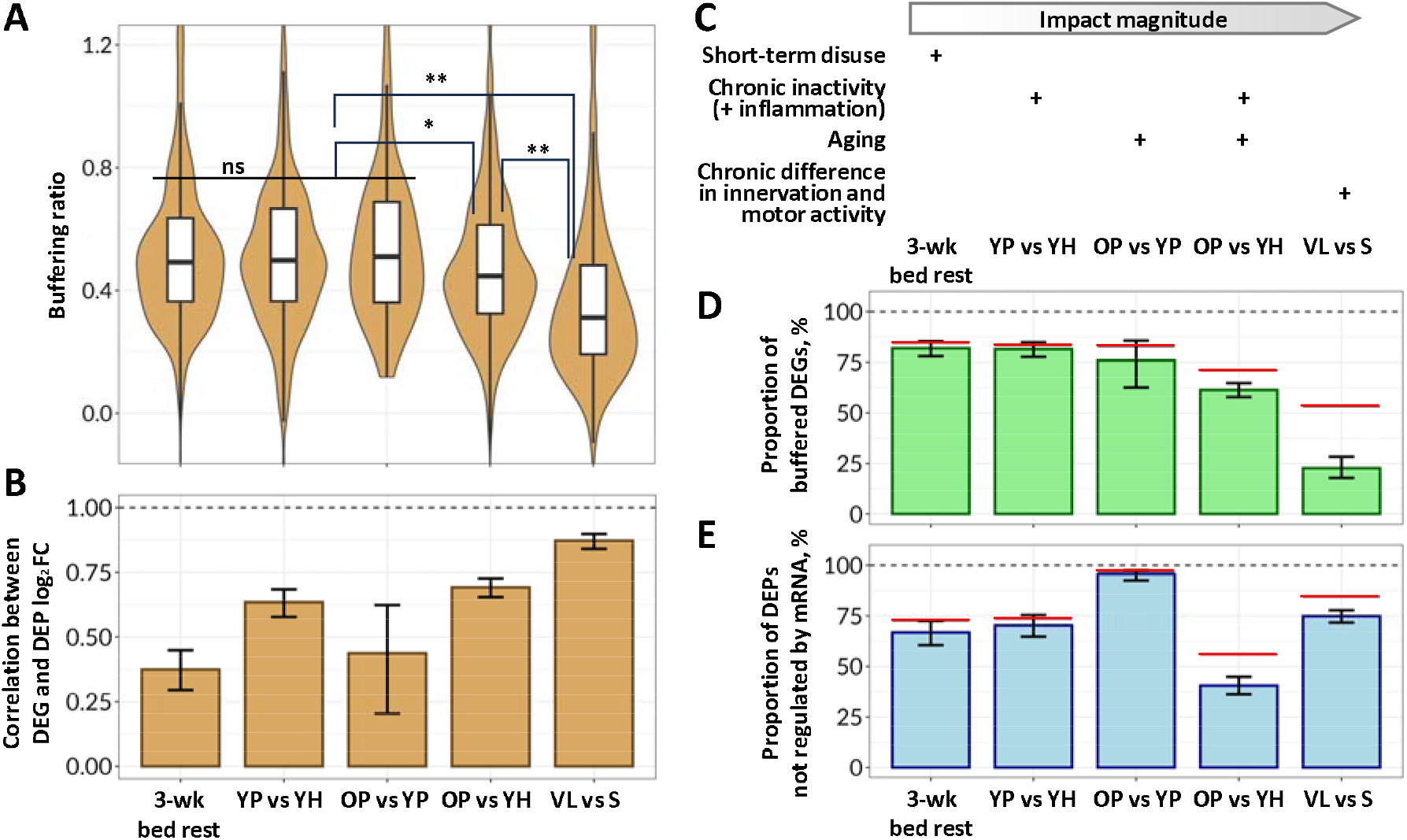
Most mRNA changes induced by short-term disuse and chronic inactivity exhibit post-transcriptional protein buffering, but complex chronic influences markedly reduce the proportion of genes with this regulation. A – Distribution of the buffering ratio for proteins encoded by differentially expressed genes (all green, red and yellow points in Fig. 2B). The Wilcoxon rank sum test with Benjamini-Hochberg correction: ns – *p_adj_* > 0.5; * – *p_adj_* from 0.09 (OP *vs.* YH compared to OP *vs.* YP) to 0.001 (OP *vs.* YH compared to YP *vs.* YH or 3-wk bed rest); ** – *p_adj_* < 0.001. B – Pearson correlation coefficients between log_2_ Fold Change of the differentially expressed genes (DEGs) and the corresponding proteins (all proteins encoded by DEGs were considered). Error bars – 95% confidence intervals. C – Experiments ranked by the impact magnitude. D – The proportion of DEGs exhibiting post-transcriptional buffering (all green points in Fig. 2B); only genes corresponding to the detected proteins (∼1,800) were included in the analysis. Error bars – 95% confidence intervals. Red lines represent the fraction of non-differentially expressed proteins, i.e., the proportion of DEGs expected to exhibit post-transcriptional buffering by chance. E – The proportion of differentially expressed proteins (DEPs) regulated by factors other than mRNA levels (blue points in Fig. 2B, anticorrelating gene-protein pairs were excluded). Error bars – 95% confidence intervals. Red lines represent the fraction of non-differentially expressed genes.

### Most mRNA changes induced by short-term disuse and chronic inactivity exhibit post-transcriptional protein buffering

Short-term (1–3 weeks) disuse leads to reduced mass, strength, aerobic capacity, and insulin sensitivity of human leg skeletal muscles [12, 20, 21]. This is associated with both a decrease in the rate of protein synthesis and large-scale changes in the transcriptome [12, 22, 23]. Surprisingly, we found that after 3-wk bed rest, changes in the expression of 82% of the differentially expressed mRNAs were compensated – that is, they did not show significant changes in the levels of the corresponding proteins. The effects of short-term disuse, in contrast to experiments with prolonged exposure, may be partly explained by the long half-life of highly abundant proteins. For instance, mass spectrometry-based analysis of isotopically labeled proteins revealed that the average half-life of ∼1,000 (predominantly highly abundant) mouse skeletal muscle proteins is ∼9–14 days [19, 24]. Indeed, using the data on protein half-lives ([19], Supporting Information Table S1), we showed that, after short-term disuse, the stability of buffered proteins was greater than that of proteins regulated at the mRNA level, whereas chronic inactivity (YP *vs.* YH) revealed no such differences (Supporting Information Fig. S1A). Despite this, during chronic inactivity, the proportion of mRNA with compensated expression changes were comparable to those observed after 3-wk bed rest (81.5% and 82%, respectively; Fig. 3D), as well as the stability of buffered proteins (Supporting Information Fig. S1B). Together, this suggests that the majority of mRNA changes induced by both short-term disuse and chronic inactivity exhibit post-transcriptional protein buffering.

### Complex chronic influences reduce the proportion of genes exhibiting post-transcriptional protein buffering

Next, the effects of more prolonged and/or complex influences, under which the greatest number of DEPs was observed (Fig. 2A), were investigated. We found that the age factor alone – comparing older and younger patients with a similar level of inactivity and inflammation (OP *vs.* YP) – actually did not change the proportion of genes exhibiting post-transcriptional protein buffering (76%; Fig. 3D). However, the combined impact of age, chronic inactivity and inflammation (OP *vs.* YH) lowered this proportion to 61% (Fig. 3D). Interestingly, when comparing muscles with different functional capabilities (*m. vastus lateralis* and *m. soleus*; VL *vs.* S) in young healthy individuals, this proportion was markedly lower (23%; Fig. 3D). In human *m. vastus lateralis*, the proportion of slow-twitch type I muscle fibers, mitochondrial content, and oxidative enzyme activity are ∼1.5 times lower than in *m. soleus*; this is associated with significant differences in the proteomic and transcriptomic profiles of type I fibers compared with fast-twitch type II fibers [25–27]. In turn, this is linked to differences in the innervation patterns of these muscle fibers at baseline and in their involvement in daily motor activity – factors that are effectively at play throughout life.

### Various factors specifically regulate post-transcriptional protein buffering

A comprehensive analysis of pan-cancer datasets identified the gene dependency score (an indicator of a gene’s importance for cancer cell survival, e.g., genes involved in basic metabolism or DNA replication), protein complex participation, the number of ubiquitination and methylation sites on a protein, and the number of transcription factors that target the gene as comparatively strong predictors of post-transcriptional protein buffering [9]. Moreover, genes related to integrin signaling, epithelial-mesenchymal transition, extracellular matrix, and cell adhesion were upregulated in highly buffering aneuploid cells compare to low-buffered cells [9]. Therefore, the genes regulated via post-transcriptional protein buffering have particular functions and certain characteristics of their proteins and, possibly, mRNAs. These data are partially consistent with the results of our study: genes exhibiting post-transcriptional buffering were enriched in functional categories related to mitochondrial respiratory complexes (and fatty acid oxidation regulators), the extracellular matrix, cell adhesion, the membrane, and the cytoskeleton (Fig. 4). Notably, the same terms were also enriched for genes whose protein abundance changed along with mRNA expression (Fig. 4). Together, these findings indicate that various physiological factors exert a specific influence on post-transcriptional protein buffering; that is, the activation of this mechanism appears to be limited to a specific set of genes [9], yet it is strongly modulated by the physiological context (e.g., kind of cell stress).

**Figure 4.**
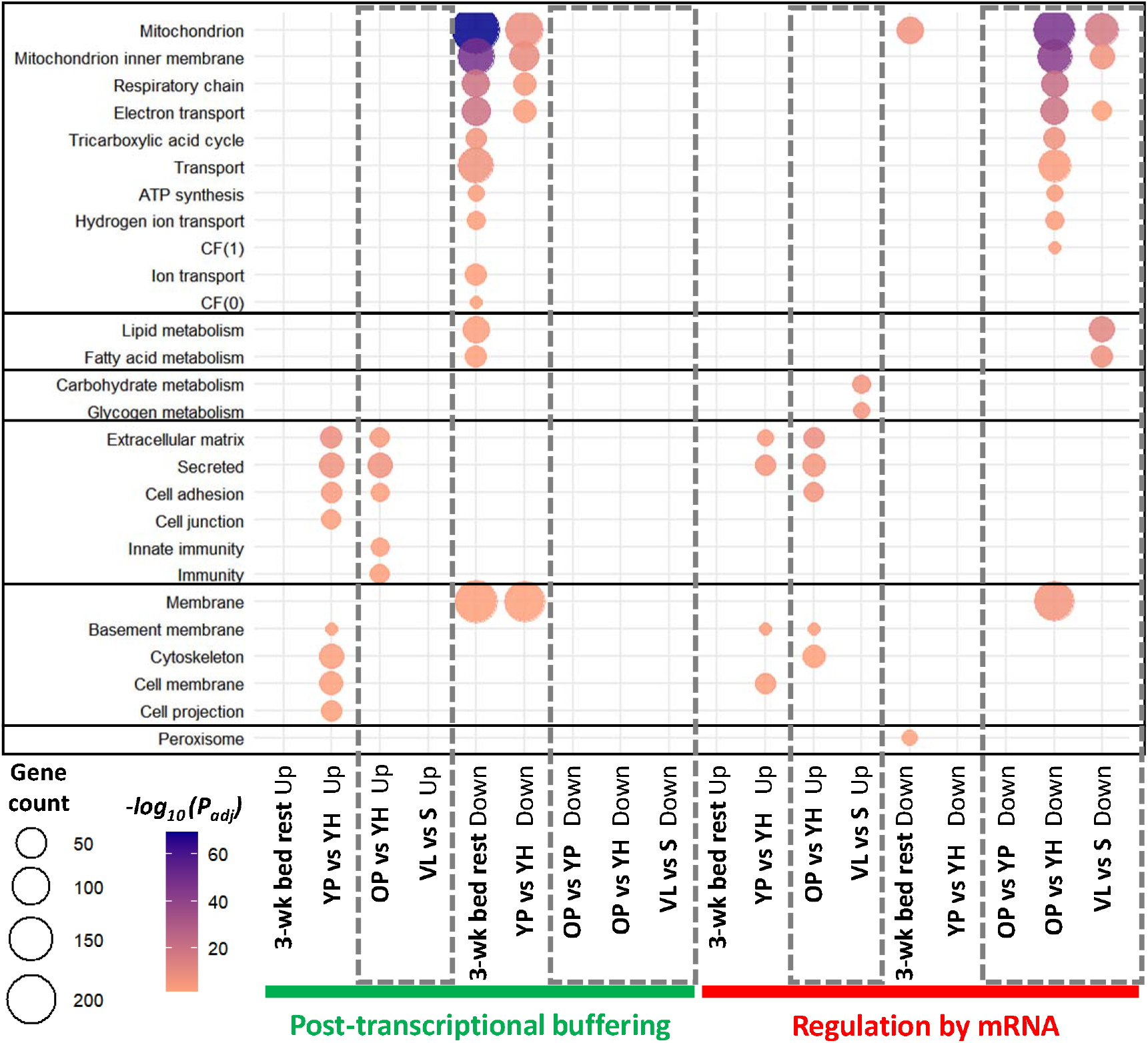
Results of functional enrichment analysis for Up- and Down-regulated mRNAs related to different patterns of gene regulation: post-transcriptional protein buffering or mRNA-level regulation of protein (all green and all red points, respectively, in Fig. 2B). Data for “OP *vs.* YP *Up*” are not presented due to the absence of genes in this group. Synonymous terms are grouped together. Dashed grey rectangles depict more prolonged and/or complex influences.

### Contribution of the regulation of protein abundance at the mRNA level to changes in the proteomic profile

Interestingly, among the proteins with altered abundance, the proportion of proteins associated with changes in mRNA expression (regulated by mRNA) was only ∼30% on average and varied significantly across experiments with no clear relation to the magnitude and complexity of the influences (Fig. 3E). For example, when examining the combined effects of aging, chronic inactivity and inflammation (OP *vs.* YH), this type of regulation was associated with changes in the majority of detected proteins (59%). However, changes in the proteomic profile associated mainly with primary aging (comparing older and younger patients with chronic inactivity and inflammation – OP *vs.* YP, see Methods) were regulated almost entirely (96%) at the post-transcriptional level (mRNA-level regulation contribution: 4%; Fig. 3E) – that is, presumably through alterations in the degradation and/or synthesis rates of these proteins [11]. The mechanisms of ubiquitin-dependent degradation of specific proteins have been extensively characterized; in addition, several potential mechanisms regulating the translation of specific proteins have been described. Examples include cap-dependent translational regulation of mRNAs containing 5’-terminal oligopyrimidine tracts (TOP and TOP-like motifs) within the 5’ untranslated region or the translation initiator of short 5’ UTR (TISU and TISU-like motifs), as well as N6-methyladenosine (m6A) modifications within the 5’ and 3’ untranslated regions [28–31]. These mechanisms make it possible to maintain the translation rate of certain mRNAs encoding proteins vital for cell survival during cellular stress or under conditions of energy deficiency.

#### Limitations and perspectives

The depth of mass spectrometry-based proteomic analysis of skeletal muscle is severely limited by the high abundance of sarcomeric proteins [12], and therefore a significant portion of regulatory proteins (typically of low abundance) was not included in our analysis. mRNAs and proteins with different functions show marked differences in expression levels and stability [32]. Therefore, it can be assumed that for low-abundance proteins, the contribution of post-transcriptional protein buffering and other mechanisms to the regulation of gene expression may differ significantly from our data.

The isobaric TMT tags used in our study may exhibit ratio compression during MS2 leading to underestimation of the magnitude of changes in the levels of certain proteins [18] and eventually overestimation of the buffering ratio. Indeed, for proteins regulated at the mRNA level, the median changes in mRNA expression across experiments were 1.2–1.4 times more pronounced than changes in the abundance of their proteins (Supporting Information Table S1). However, since we mostly performed inter-conditional comparisons and did not use the magnitude threshold for protein changes, the MS2 ratio compression would have a negligible impact on our results.

A key limitation of our study is that we did not investigate the translation rate/efficiency or the degradation rate of individual proteins. This prevents us from drawing conclusions regarding the contribution of various mechanisms to post-transcriptional protein buffering. This area appears highly promising for future research.

## Conclusions

In conclusion, our study revealed, for the first time, the role of post-transcriptional protein buffering in gene expression regulation *in vivo* – in human skeletal muscle under various physiological conditions. Three-quarters of changes in mRNA expression induced by short-term disuse or chronic inactivity were compensated by post-transcriptional protein buffering. However, this proportion was markedly lower under complex chronic influences (combined impact of aging, chronic inactivity and inflammation) and in the comparison of skeletal muscles with differing functional capabilities. The activation of this mechanism in skeletal muscle is apparently limited to genes with particular functions and with certain characteristics of their proteins and, possibly, mRNAs, yet it is strongly modulated by the physiological context (e.g., kind of cell stress). Finally, we examined the contribution of protein abundance regulation at the mRNA level to changes in the proteomic profile. Among the proteins with altered abundance, the proportion of proteins regulated by mRNA was only ∼30% (range 4% to 59%), indicating a strong contribution of post-transcriptional regulation via protein synthesis and/or degradation. These findings expand our understanding of the mechanisms regulating gene expression and may be used to develop targeted approaches to affect these processes in human skeletal muscles.

## Data linking

Raw transcriptomic data have been deposited in NCBI GEO: GSE310858 (3-wk bed rest and VL *vs.* S) and GSE242202 (studies with patients). Processed proteomic data are available in Supporting Information Table S1.

## Acknowledgements

The authors thank PhD P.A. Makhnovskii (IBMP of the RAS) for excellent technical support.

## Author contributions

Conceptualization – DVP, IVK; investigation – DVP, MAO, AIB; data curation – DVP; formal analysis – DVP, MAO, AIB; writing – original draft – DVP, AIB; writing – review & editing – DVP, IVK, MAO, AIB.

## Supporting Information

**Supporting Information Table S1.** Protein and buffering ratio data.

**Supplementary Figure S1.**
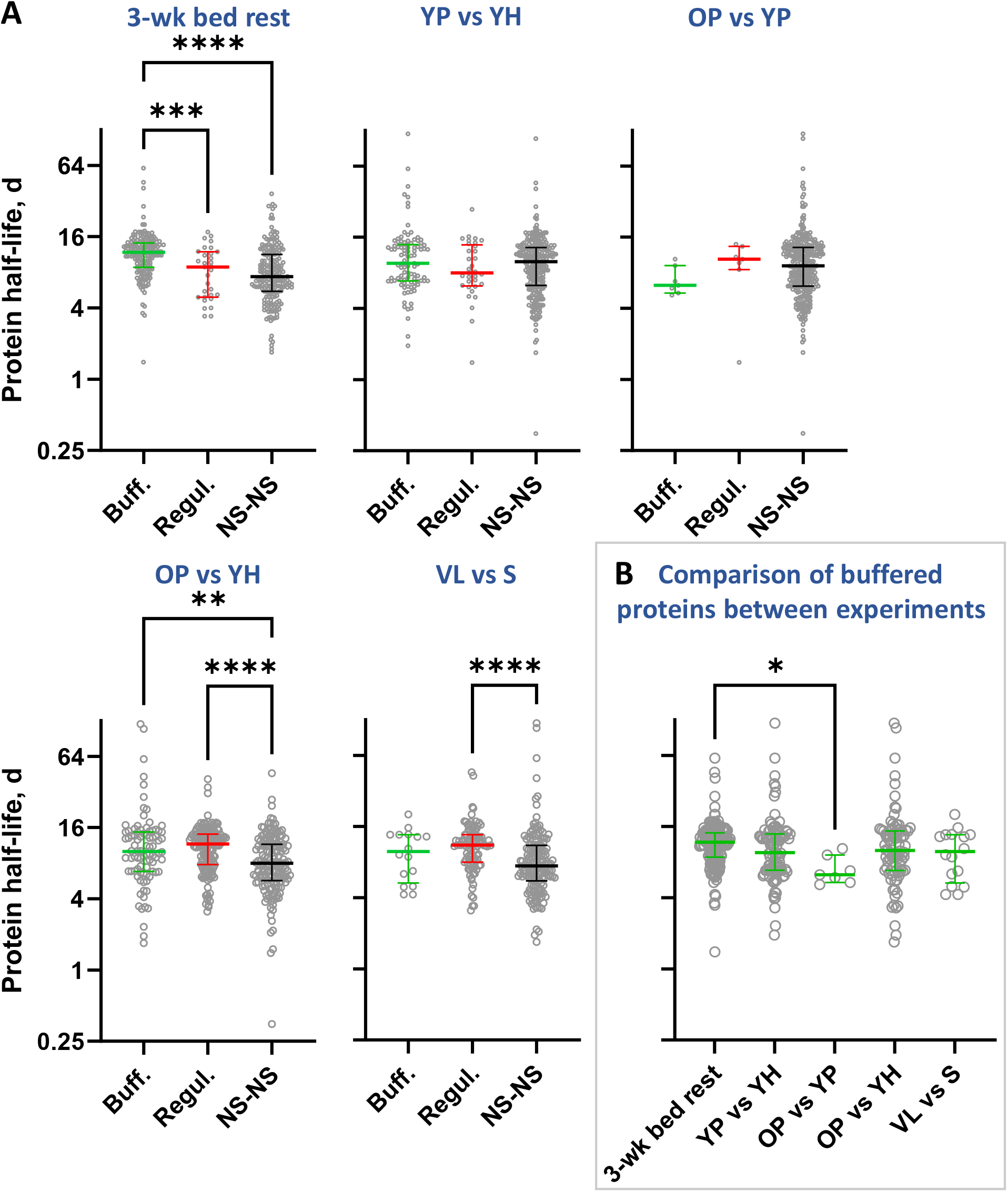
Comparison of protein stability between experiments. A – Comparison, in each experiment, of genes encoding proteins that exhibit post-transcriptional buffering (Buff.), mRNA-level regulation (Regul.), and no changes in the mRNA and protein levels (NS-NS). B – Comparison of experiments for genes encoding proteins that exhibit post-transcriptional buffering. One-way Kruskal-Wallis ANOVA with Dunn’s test; *, **, ***, **** – *p_adj_* <0.05, 0.01, 0.001, and 0.0001, respectively.

